# Ammonium-nitrogen coupled with phosphorus uptake and transport in the arbuscular fungus–cotton symbiotic system

**DOI:** 10.64898/2026.12.15.774109

**Authors:** Jin Hairu, Zhou Duanxu, Han Jianbang

## Abstract

This study aimed to investigate the uptake of various nitrogen (N) sources by the extraradical mycelium (ERM) under varying phosphorus (P) concentrations and to evaluate the expression of key functional genes within the intraradical mycelium of arbuscular mycorrhizal (AM) fungi. Compared with P-deficient controls, ERM exposed to low P conditions plus ^15^urea or ^15^(NH_4_)_2_SO_4_, or ^15^Gln increased ^15^N abundance in mycorrhizal root. KNO_3_ suppressed the expression of *GiCAR1, GintAMT2*, and *GintAMT3* regardless of P levels. Under low P conditions, *GintAMT3* expression was significantly upregulated, whereas under high P conditions, *GintAMT1* expression was significantly downregulated. When the ERM exposed to urea, or Gln plus either low or high P level, N uptake and transport by AMF were facilitated, suggesting that ammonium-N uptake and transport are coupled with P. In contrast, ERM under high P level inhibited ammonium-N uptake and transport via AMF. When KNO_3_ served as the sole N source, ^15^N abundance in mycorrhizal cotton did not differ between P levels, indicating that nitrate uptake and transport were not coupled with P and were directly transported and transferred to the host plant, which differ from ammonium utilization through the arginine biosynthesis pathway.

## INTRODUCTION

Arbuscular mycorrhizal fungi (AMF) represent a potential strategy to enhance soil fertility and promote plant growth (Ramazanoglu et al., 2025). As key components of the rhizosphere microbial community in natural ecosystems, AMF promote soil nutrient cycling. Nitrogen (N) and phosphorus (P) are the two most limiting mineral nutrients for plant growth; correspondingly, AMF facilitate the uptake of orthophosphate (Pi) and N from the soil (Wu et al., 2024). Mycorrhizal plants utilize a specialized pathway via the AM fungal symbiont. This symbiotic P uptake involves the acquisition of Pi from the soil solution by extraradical mycelia, followed by translocation to the root and transfer to host cells (Ferrol et al., 2019). It is commonly accepted that P acts as a major regulator of AM symbiosis establishment and efficiency. High levels of P fertilizer suppress mycorrhizal root colonization (Balzergue et al., 2013) and directly inhibit spore germination by reducing the biosynthesis of strigolactones and symbiotically associated Pi transporters (Adeyemi et al., 2021). While previous studies have emphasized that the primary function of AMF is to promote P acquisition (Müller and Harrison, 2019), these fungi also play a key role in N uptake, transport, and metabolism (Xie et al., 2022).

N is a crucial element for the growth of plants and microbes (Meng et al., 2024). AMF enhance organic matter decomposition to help plants uptake N, contributing to N fixation and influencing the soil N cycle (Sun et al., 2023). Mäder et al. (2020) revealed that AMF can absorb and transport up to 42% of N via the mycorrhizal uptake pathway in tomatoes. Furthermore, Tanaka et al. (2005) reported that extraradical mycelium (ERM) associated with symbiotic AMF accounts for 74% of aboveground N absorption in maize. Additionally, Jin et al. (2012) demonstrated that NH_4_^+^ taken up by ERM is assimilated through the Gln synthetase/glutamate synthase pathway and metabolized into arginine (Arg) with Ri T-DNA transformed carrot root as host plant. This synthesized Arg is the primary form in which N is transported from the ERM to the intraradical mycelium (IRM), where it is catabolized into urea and ornithine (Tian et al., 2010; Jin et al., 2012). Arg is the predominant free amino acid in the ERM; isotopic tracing has shown that almost all Arg molecules become labeled within 3 weeks of supplying ^15^NH_4_^+^ to the fungal compartment (Jin et al., 2005). However; ammonium-nitrogen coupled with phosphorus uptake and transport in the whole plant cotton colonized with AM fungal system were not examined.

On the genes involved in ammonium uptake in AM symbiosis, three high-affinity ammonium transporter (AMT) genes—*GinAMT1, GinAMT2*, and *GinAMT3*—have been identified in the AM fungus *Rhizophagus irregularis*. The functions of AMTs in response to AM colonization have been characterized in several plant species. In *Lotus japonicus*, the expression of *LjAMT2;2* (a high-affinity AMT gene) is highly upregulated in root cells containing arbuscules. In *Medicago truncatula*, the expression of three AMT2 proteins is induced by AM colonization *GintAMT1 and GintAMT2* are expressed in both ERM and IRM and participate in NH_4_^+^ uptake from the soil solution; these genes show high-affinity NH_4_^+^ transport activity in yeast AMT triple-deletion mutants (Lopez-Pedrosa et al., 2006; Perez-Tienda et al., 2011). GintAMT3 localizes to the fungal membrane, encodes low-affinity transport activity, and is constitutively expressed in the IRM (Calabrese et al., 2016). While AMT genes have been studied in species including *Lotus japonicus* (Guether et al. 2009), *Glycine max* (Kobae et al. 2010), *Oryza sativa* (Pérez-Tienda et al. 2014), *Medicago truncatula* (Breuillin-Sessoms et al. 2015), and *Sorghum bicolor* (Koegel et al. 2013), however; the studies on the expression of AMTs in the mycorrhizal symbiosis of cotton under different N sources and P level were unclear.

The objective of this study is to investigate the correlation between different form nitrogen uptake, Arg accumulation and P transport in the AM fungus–cotton symbiotic system, and how different N forms at varying P concentrations affect the expression of key genes involved in N transport within symbiotic roots. Acquiring a more comprehensive understanding of the influence and regulatory mechanisms of N transport in the AM fungus–cotton symbiosis under diverse P concentrations is essential for exploring potential applications of AMF as biofertilizers, biocontrol agents, and bioregulators in cotton cultivation. In this study, various forms of N (nitrate, ammonium, amide, and amino acid) under different P conecntrations were employed as treatments via three-compartments mycorrhizal systems to examine their absorption and utilization by the symbiotic organisms, as well as the molecular mechanisms underlying N transport.

## MATERIALS AND METHODS

### Materials

Upland cotton cv. R15 (*Gossypium hirsutum* Linn) was provided by the Chinese Academy of Agricultural Sciences (Beijing, China), and the AM fungus *Rhizophagus irregularis* was obtained from the Microbiology Laboratory at Zhejiang Normal University.

### Seedling cultivation and growth conditions

Cotton seeds were delinked with concentrated sulfuric acid, thoroughly washed and neutralized to remove acid residue, and then dried for subsequent use. Seeds were inoculated into MS culture medium using an embryo-root tip contact cultivation technique and germinated in the dark at 28 ± 2°C. Once the plants had developed two to three true leaves, a co-cultivation system was established. Two cotton seedlings with comparable root and shoot development were selected and transferred to a three-compartments culture box. Sterilized river sand was used as the culture medium to eliminate non-mycorrhizal interference. Each plant was inoculated with 2 mL (approximately 500 spores) of fungal inoculum and cultivated in the mycorrhizal compartment at 28°C. To maintain moisture, 10 mL of Hoagland nutrient solution (Hoagland et al.,2018) was added to the mycorrhizal compartment every 5 days. After 65 days of culture, a 5-day starvation treatment was implemented to completely deplete nutrients within the culture compartment.

### ^15^N labeling in the ERM

To limit both N and P in the mycorrhizal chamber, 10 mL of modified Hoagland’s nutrient solution was applied for 5 days. In the hyphal compartment, different concentrations of KH_2_PO_4_ (0, 35, and 700 μmol/L) were applied in combination with 4 mmol/L of the following ^15^N-labeled sources: K^15^NO_3_ (nitrate), ^15^urea (amide), (^15^NH_4_)_2_SO_4_ (ammonium), and ^15^Gln (amino acid). A total of 12 treatments with three replicates each were conducted over 30 days, using a P-free treatment as the control. Fresh mycorrhizal samples were collected 12 h after the final application to capture the rapid gene expression response of the AMF (Kikuchi et al., 2014).

### Determination of total N/P and Arg content

Cotton stems, leaves, and roots were stored at −80°C for subsequent N and P analysis. Total N content was determined using the Kjeldahl method (Riley et al., 2002), while total P was quantified via the molybdenum antimony colorimetric technique (Zhang et al., 1992)]. For hyphal analysis, 500 mg of mycelium was placed in a porcelain mortar, mixed with deionized water, and homogenized. The mixture was sieved using 80-mesh and 400-mesh screens repeatedly until the effluent was transparent. Mycelium retained on the 400-mesh sieve was transferred to a 10 mL centrifuge tube and centrifuged at 3000 rpm for 10 min. Following centrifugation, samples were freeze-dried at −50°C for 24 h. To extract Arg, 0.01 g of freeze-dried mycelium was immersed in 5 mL of anhydrous ethanol for 3 h. The sample was then ground with quartz sand, transferred to a 50 mL centrifuge tube with an additional 10 mL of anhydrous ethanol, and subjected to ultrasonication for 1 h. After centrifugation, the supernatant was collected, dried at 40°C for 24 h, and redissolved in 3 mL of deionized water. For colorimetric determination, the solution was sequentially treated with sodium hydroxide (40 g/L), α-naphthol isobutanol (80 g/L), and butanone isobutanol (0.5 mL each). The mixture was vortexed and incubated in a 30°C water bath for 15 min. Finally, absorbance was measured at 540 nm to determine Arg content.

### NMR analysis of ^15^N isotope content

Precisely 1 g of desiccated mycorrhizal cotton root was transferred into a digestion tube containing 0.9 g of salicylic acid and 10 mL of concentrated sulfuric acid. The mixture was incubated at room temperature for 30 min to degas, after which 0.3 g of copper sulfate, 3 g of potassium sulfate, and 0.5 mL of hydrogen peroxide were added. Digestion was conducted at 400°C until the solution reached green clarification. The resulting digest was distilled using a Kjeldahl apparatus with 20 mL of 10 mol/L NaOH. A 25 mL volume of standard sulfuric acid (0.5127 mol/L H_2_SO_4_) served as the absorbent liquid until the distillate reached 150 mL. The liquid was then concentrated to approximately 1.5 mL via rotary evaporation. Subsequently, 0.5 mL of chlorosulfonic acid and 1 mL of DMSO-d6 were added to the centrifuge tube and mixed thoroughly. Following 30 min of ultrasonication, the ^15^N isotopic abundance in the roots was measured using an Ascend™ 600 NMR spectrometer.The ^1^H spectrum was obtained with 2048 transients at 400 MHz with a 30° pulse width, spectral width of 6000 Hz, pulse delay of 5 s and acquisition time of 2 s at 25°C. The triplet resonance of the ^1^H–^14^N and doublet resonance of the ^1^H–^15^N protons were observed centered at 3.72 ppm relative to the H_2_O resonance at 4.67 ppm with ^1^H–^15^N couplings of 53 and 74 Hz, respectively. The integrated area of the ^1^H–^15^N doublet resonances divided by the sum of the doublet and triplet resonances yielded the percentage ^15^N of the total N in the mycorrhizal tissue.

### Gene expression analysis via real-time polymerase chain reaction (qPCR)

The relative expression of the Arg decarboxylase gene GiCAR1 and AMT genes GintAMT1, GintAMT2, and GintAMT3 was determined using qPCR. Total RNA was extracted from fresh cotton roots using the UNIQ-10 Column Trizol Kit and verified by electrophoresis (Fig.1). Reverse transcription was performed using the HiScript Q RT SuperMix for qPCR (+gDNA wiper) according to the manufacturer’s protocol. Primer sequences for target and housekeeping genes were designed using Primer Premier 5.0 (Table 1). PCR was conducted using a LightCycler® 480 II platform with the following thermal profile: an initial denaturation at 95°C for 3 min, followed by 45 cycles of denaturation at 95°C for 5 s, and a combined annealing/extension step at 60°C for 30 s. Relative mRNA expression was calculated using the 2^−ΔΔCt^ method, with the 40S ribosomal protein S4 serving as the internal reference. The primer amplification efficiency was assumed to be 100%, and expression levels were normalized to the control group.

**Figure 1.**
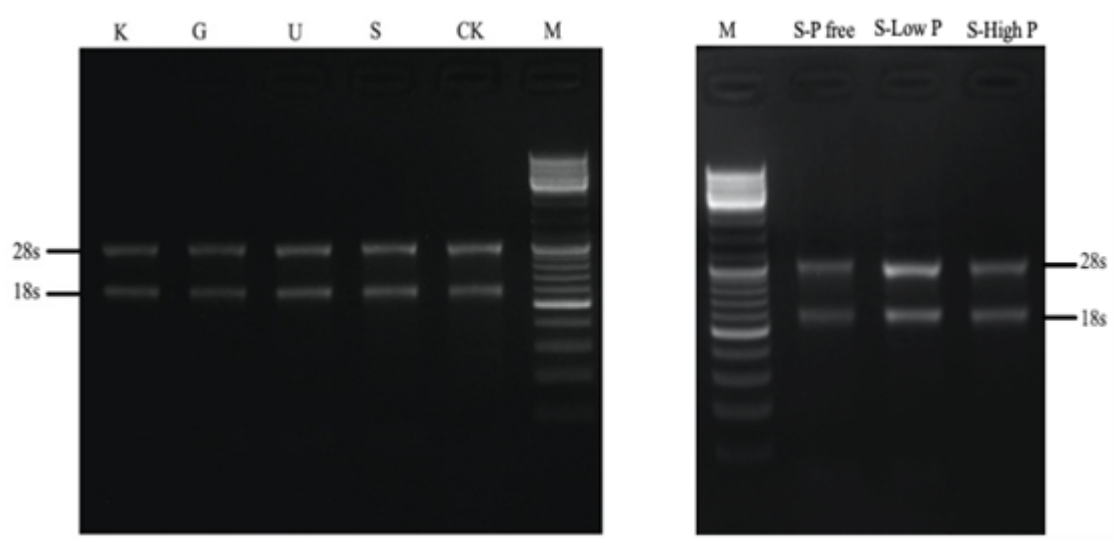
RNA electrophoresis results.

**Table 1.**
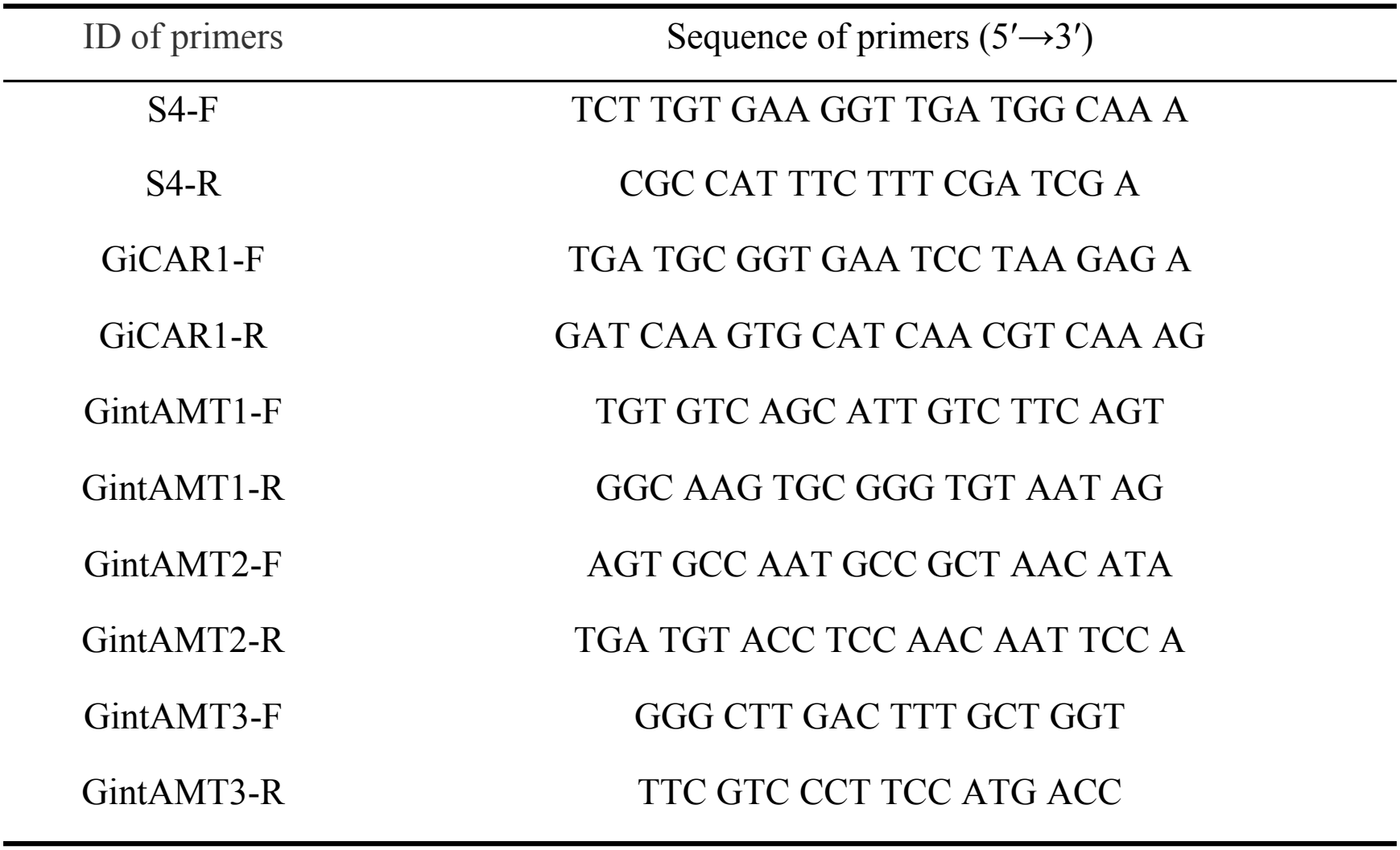
Primers used in the experiment.

## RESULTS AND ANALYSIS

### Effects of different P levels on biomass and N/P content of AM fungus–cotton symbionts

Under low P conditions, within each N group, the application of (NH_4_)_2_SO_4_ and Gln significantly increased the aboveground biomass of cotton plants to 1.12 ± 0.16 g and 0.90 ± 0.26 g, respectively (P < 0.05). Simultaneously, treatments with (NH_4_)_2_SO_4_, KNO_3_, and urea significantly increased root biomass to 0.18 ± 0.04 g, 0.16 ± 0.02 g, and 0.15 ± 0.02 g, respectively (P < 0.05). At high P levels, N treatments did not significant affect aboveground biomass; however, application of (NH_4_)_2_SO_4_ and KNO_3_ maintained a positive effect on root biomass accumulation. Notably, compared with low P treatments, high P exposure resulted in a decline in both aboveground and root biomass across all N treatments.

Variations in stem and leaf N and P content across treatments (Fig. 2) revealed a significant interaction between P levels and N sources.For each N treatment, the N content of mycorrhizal cotton plants supplied with (NH_4_)_2_SO_4_, urea, and Gln increased with rising P levels. Among these treatments, (NH_4_)_2_SO_4_ under high P conditions gave the highest N accumulation (34.07 ± 2.23 mg/g), followed by urea (32.49 ± 1.17 mg/g).

**Figure 2.**
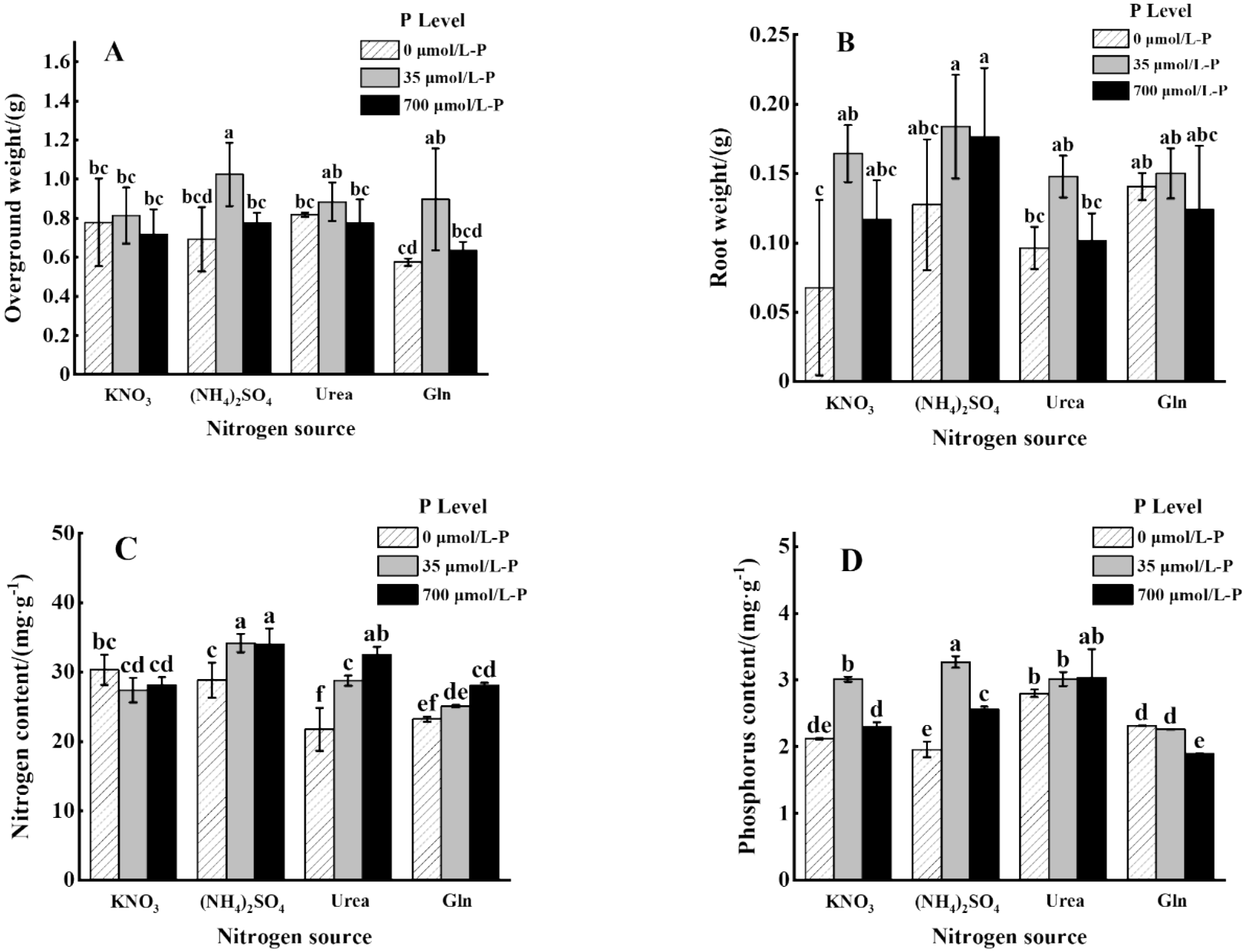
Effects of various nitrogen sources and phosphorus levels on biomass and nutrient (nitrogen and phosphorus) contents in cotton mycorrhiza. Note: A: aboveground biomass; B: root biomass; C: nitrogen content; and D: phosphorus content.

Regarding P accumulation, KNO_3_ and (NH_4_)_2_SO_4_ treatments significantly increased plant P content under low P exposure (P < 0.05), reaching 3.01 ± 0.04 mg/g and 3.27 ± 0.09 mg/g, respectively. However, under high P conditions, only (NH_4_)_2_SO_4_ further promoted P accumulation. In contrast, KNO_3_ and urea did not significantly increase P content (P > 0.05), and Gln treatment exhibited an inhibitory effect on the accumulation of P in symbiotic plants.

### Effects of P availability on Arg accumulation in the ERM of the AM fungus–cotton symbiotic system

Arginine (Arg), a key intermediate in nutrient translocation between AMF and host plants, serves as a direct indicator of the fungal capacity to sequester and assimilate various N forms during N–P coupling. Arg concentration within the ERM were quantified using a hyphal compartment (Fig. 3).

**Figure 3.**
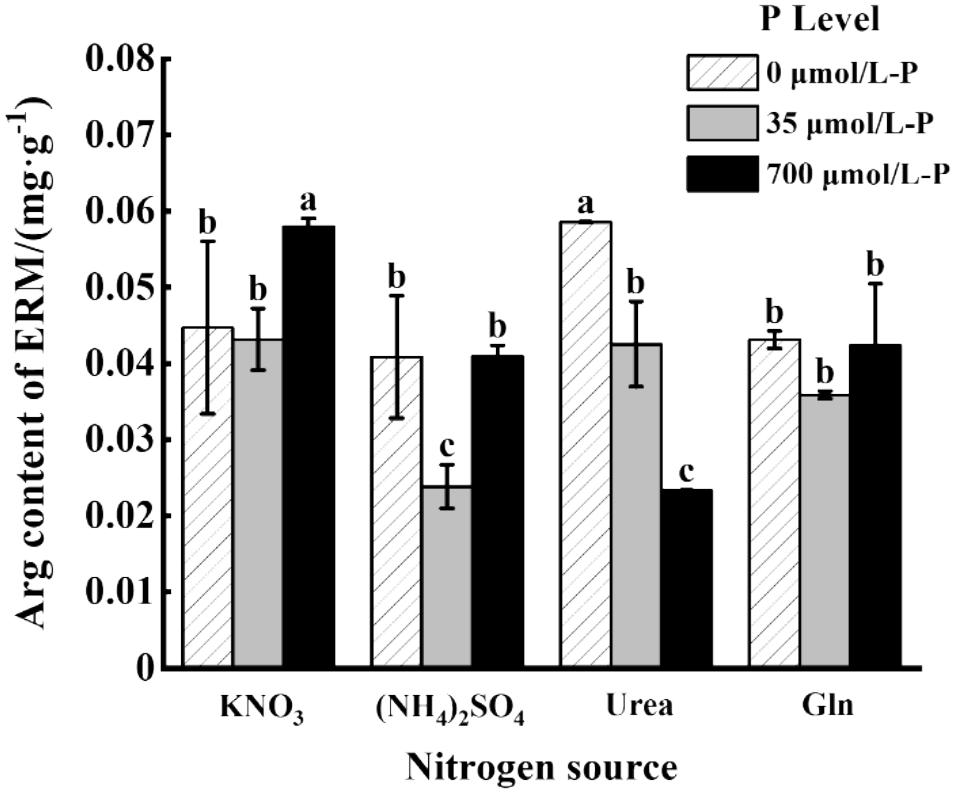
Arg accumulation in the ERM of the AM fungus–cotton symbiotic system under varying P concentrations.

Under low P conditions, all N treatments reduced in ERM Arg content relative to the control, with significant decreases observed in the (NH_4_)_2_SO_4_ and urea groups (P < 0.05). Conversely, under high P conditions, the application of NH_4_^+^-N, NO_3_^−^-N, and Glu-N promoted Arg accumulation. Notably, the NO_3_^−^-N treatment had a significant stimulatory effect (P < 0.05), reaching 0.058 ± 0.001 mg/g, whereas amide-N significantly suppressed Arg accumulation (*P* < 0.05).

### Variations in N transport by the ERM of AMF under different P concentrations

Isotope tracer analysis was used to investigate variation in N transport by the ERM of AMF under different P concentrations. ^15^N was detected in mycorrhizal cotton plants across all treatment groups (Fig. 4), confirming the ability of AMF hyphae to efficiently transport and transfer N to the host plant. In the absence of P application, ^15^N abundance in mycorrhizal cotton varied with N source in the order: NO_3_^−^-N > NH_4_^+^-N > urea-N > Glu-N. Specifically, plants associated with ERM exposed to ^15^N-NO_3_ ^−^ showed a ^15^N abundance of 6.96 ± 0.98%. Compared with the P-free controls, low P levels increased ^15^N abundance under all N treatments. Significant increases in ^15^N of mycorrhizal cotton plants were specifically observed in the (NH_4_)_2_SO_4_ (7.60 ± 1.06%) and urea (6.47 ± 2.41%) treatments. Under high P conditions, ^15^N abundance increased significantly (P < 0.05) in plants exposed to ^15^N-urea and ^15^N-Glu, with the former reaching 6.77 ± 0. 44%. In contrast, a non-significant reduction was observed in the ^15^N-NO_3_^−^ treatment (P > 0. 05), whereas the ^15^N-NH_4_^+^ treatment showed a significant decrease in ^15^N abundance (P < 0. 05).

**Figure 4.**
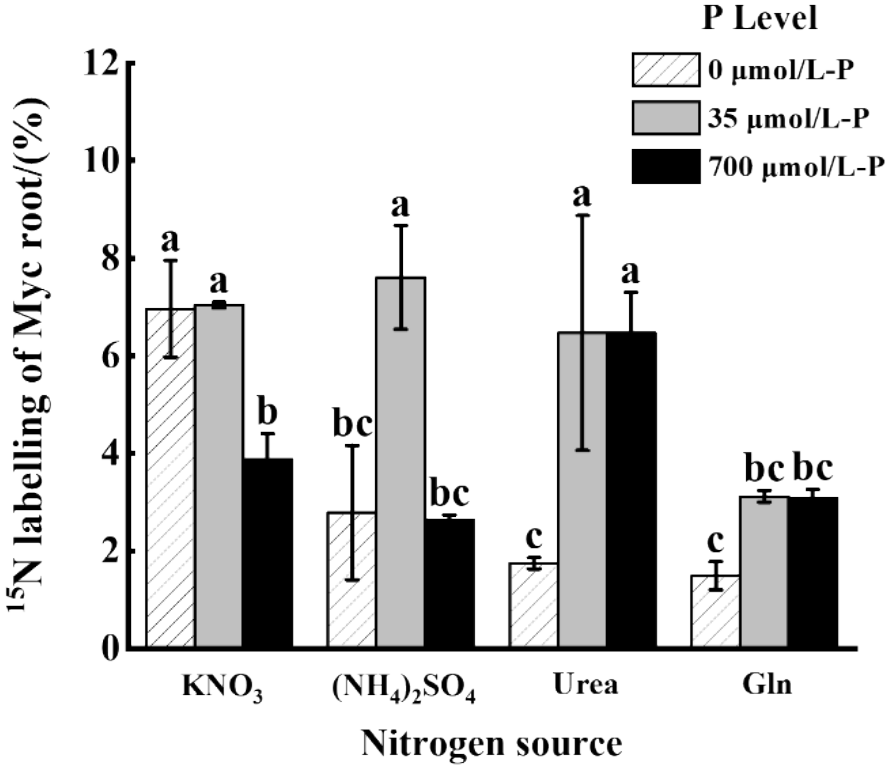
Effect of P levels and N forms on ^15^N labeling of mycorrhizal cotton plants by AMF-mediated N transport via the ERM.

### Effect of N–P uptake on the relative expression levels of genes encoding ammonium transport proteins and Arg decomposition enzymes in mycorrhizal cotton roots

Under both low and high P conditions, the expression of *GiCAR1, GintAMT2*, and *GintAMT3* was downregulated when KNO_3_ served as the sole N source for the ERM; however, *GintAMT1* expression was not detected. When (NH_4_)_2_SO_4_ was used as the sole N source for the ERM, low P treatment decreased *GiCAR1* expression, whereas *GintAMT1* and *GintAMT2* expression levels remained unchanged. *GintAMT3* expression was significantly higher, reaching 1.63-fold the control level under low P conditions, but showed no significant changes under high P conditions. When urea was used as the sole N source for the ERM, both *GiCAR1* and *GintAMT3* were upregulated with increasing P levels. In contrast, *GintAMT1* and *GintAMT2* showed no detectable expression under these conditions. When Gln was used as the sole N source for the ERM, both low and high P treatments significantly upregulated *GintAMT1* expression, reaching 1.92- and 2.02-fold of control levels, respectively (Fig.5). Conversely, no significant changes were observed for *GiCAR1, GintAMT2*, or *GintAMT3*.

**Figure 5.**
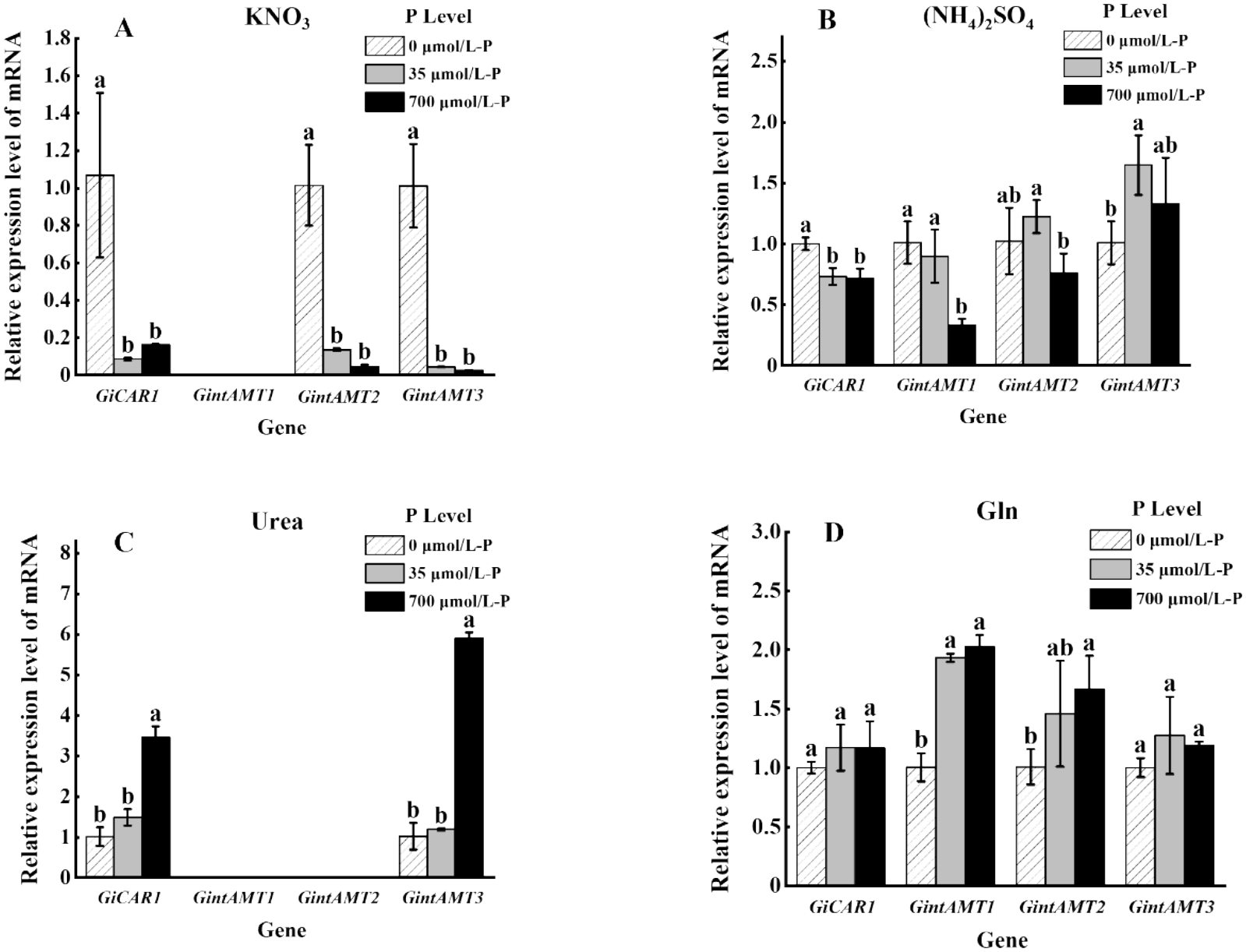
Effects of N–P uptake on the relative expression of *GiCAR1* (encoding an Arg catabolic enzyme) and *GintAMT1, GintAMT2*, and *GintAMT3* (encoding ammonium transporters) in mycorrhizal cotton roots.

## DISCUSSION

### Effect of AMF-mediated N and P transport on cotton biomass under different P levels

AMF enhance plant nutrition, particularly P acquisition, thereby improving growth and crop productivity (Cely et al., 2016). The primary function of AMF involves the uptake of phosphate via the ERM and its subsequent transfer to the host plant. In this study, AMF inoculation combined with (NH_4_)_2_SO_4_ and 35 μmol/L P significantly increased the weight of cotton stems, leaves, and roots. These biomass gains were notably greater than those observed at 700 μmol/L P when compared with other N sources.

These results are consistent with the findings of Gao et al. (2020), who demonstrated that AMF inoculation significantly enhances P acquisition and growth in cotton, reporting a yield increase of 28.54% over non-inoculated controls. Furthermore, at 35 μmol/L P, P accumulation in AMF-inoculated cotton supplied with (NH_4_)_2_SO_4_ exceeded that in plants supplied with KNO_3_, urea, or Gln. As P is an essential macronutrient for all living organisms, its efficient acquisition is critical for plant development (Malhotra et al., 2018).

Under high P conditions, the application of (NH_4_)_2_SO_4_, urea, and Gln promoted N accumulation but did not affect P accumulation. This finding is consistent with the results of Zhou et al. (2014), who reported that high P levels primarily enhance N accumulation in mycorrhizal cotton while having negligible or even negative effects on biomass and P content. Because NH_4_^+^ is more energy-efficient to assimilate than NO_3_^−^, its application under high P conditions is advantageous for the growth of mycorrhizal cotton in terms of energy conservation. Conversely, field experiments by Li et al. (2020) suggested that NO_3_^−^-N was more favorable for biomass accumulation in mycorrhizal maize under high P conditions. Nevertheless, the importance of the mycorrhizal pathway remains clear; for example, mycorrhizal rice can obtain over 40% of its N and 70% of its total P through this fungal association (Wang et al., 2020).

### N uptake and translocation from ERM to roots of cotton under different P levels

Isotope tracing and residual Arg analysis of the ERM revealed that increased P application significantly enhanced ^15^N abundance in urea-treated mycorrhizal fungi, indicating improved N uptake and translocation to cotton roots. Additionally, a significant reduction in residual Arg within the ERM suggests an N–P coupled transport mechanism. Under P-deficient conditions, ^15^N abundance was significantly higher in mycorrhizal roots treated with KNO_3_ than in those treated with (NH_4_)_2_SO_4_, indicating distinct transport pathways for NO_3_^−^ versus NH4^+^. AMF assimilate both organic and inorganic N, including NH_4_NO_3_, Glu, Gln, Asn, and alanine, from the soil. Johansen *et al*. (1996) demonstrated that *G. intraradices* cultured in a medium containing ^15^NH_4_^+^ produced high levels of ^15^N-labeled amino acids in the ERM, primarily glutamate (Glu), asparagine (Asn), aspartate, and alanine. These findings suggest that AMF take up various forms of N via the ERM and transport Arg to plant roots. Under 35 μmol/L P, (NH_4_)_2_SO_4_ treatment enhanced ^15^N abundance in AM roots while reducing Arg content in hyphae. However, under high P conditions, urea-N and Gln-N increased ^15^N enrichment in mycorrhizal cotton roots but decreased Arg content in the ERM. These results indicate that Arg content in the ERM, together with ^15^N abundance in mycorrhizal roots, reflects a linkage between N and P during nutrient transport. Rui et al. (2022) suggested that NO_3_^−^ and NH_4_^+^ are metabolized into Arg and transported to the IRM concurrently with polyphosphates derived from Pi. Mycorrhizal cotton with ERM exposed to NO_3_^−^ showed reduced ^15^N enrichment and increased Arg content in hyphae, whereas ERM exposed to high P conditions promoted urea-N and Gln-N uptake by AMF and N accumulation as Arg within hyphae. However, ERM exposed to NH_4_^+^-N showed no significant effect on N absorption at the same P level, indicating that (NH_4_)_2_SO_4_ or nitrate was not efficiently assimilated through the ERM under high P conditions.

The reason may be that, similar to the mechanism in plant roots, excessive application of phosphoric acid (or phosphate fertilizer) can inhibit plant nitrogen (N) uptake, a phenomenon attributable to the “antagonistic effect” among nutrient elements. Phosphate ions readily combine with soil cations such as calcium, magnesium, iron, and aluminum to form insoluble phosphate compounds, indirectly affecting the stability and availability of nitrogen forms (e.g., ammonium nitrogen). High phosphate concentrations may interfere the activity of root nitrate (NO_3_^-^) or ammonium (NH_4_^-^) transporter proteins, leading to roots competitive uptake of N or P nutrients by roots. Besides, excess phosphorus facilitates the precipitation of zinc phosphate, resulting in zinc deficiency. Given that zinc serves as a cofactor for various nitrogen-metabolizing enzymes, this deficiency further impedes nitrogen utilization.

### Expression of AMT genes in mycorrhizal cotton roots under P levels

AMF absorb N from the soil, with AMTs specifically facilitating the uptake of NH_4_^+^-N (Jing et al., 2022). Three AMT genes (*GintAMT1, GintAMT2*, and *GintAMT3*) have been identified in *Rhizophagus irregularis* (Kobae et al., 2010). Our results show that the relative expression levels of *GintAMT1* and *GintAMT2* in AM roots increased significantly at both 35 and 700 μmol/L P when Gln-N was present, but these genes were not expressed under urea-N at the same P concentrations. Conversely, *GintAMT3* expression increased significantly under urea-N at 700 μmol/L P compared with KNO_3_, (NH_4_)_2_SO_4_, and Gln-N. While *GintAMT1* and *GintAMT2* are expressed in both the ERM and IRM to facilitate NH_4_^+^ absorption and recovery (Pérez-Tienda et al., 2011), *GintAMT3* is primarily expressed in the IRM and regulated by matrix concentration and carbon source. In this study, the upregulation of *GintAMT3* in mycorrhizal cotton roots under high P and urea-N suggests that P application may enhance ammonium flux at the biotrophic interface, consistent with previous findings by Calabrese et al. (2016).

## CONCLUSION

Under low P conditions, NH_4_^+^-N was more effective than NO_3_^-^-N in promoting biomass accumulation and increasing N and P contents in mycorrhizal cotton plants. Specifically, (NH_4_)_2_SO_4_ and KNO_3_ treatments increased root biomass. Under high P conditions, exposing the ERM to (NH_4_)_2_SO_4_, urea, and Gln promoted N accumulation in the plants. These results indicate that ammonium-N primarily drives N accumulation under both low and high P levels, suggesting that ammonium-N is taken up and transported via the ERM in a process coupled with P.

When urea served as the N source, the high expression of *GiCAR1* suggested that increased P levels enhance Arg transport to the IRM. In contrast, the other N treatments showed no significant change in *GiCAR1* expression, which may trigger arginase activity within the IRM. Arg in the IRM is broken down into NH_4_^+^ through the action of arginase and urease; consequently, *GiCAR1* expression decreased as Arg concentration declined. When Gln was applied as the N source, *GintAMT1* showed high expression, indicating a potential abundance of NH_4_^+^ within the IRM under both low and high P conditions. When (NH_4_)_2_SO_4_, urea, and Gln were used as the sole N sources, *GintAMT3* expression increased under both low and high P conditions, indicating that P application might enhance ammonium flux at the arbuscular nutrient interface. However, when KNO_3_ was the sole N source, P application significantly reduced *GintAMT3* expression, resulting in no ammonium N–P coupling effect in the ERM.

## Acknowledgements

This research was supported by National Natural Science Foundation of China project (Project No. 41371291).

